# Telecom-band interferometric near-infrared spectroscopy (telecom iNIRS) trades late photons for slower tissue decorrelation

**DOI:** 10.64898/2026.12.04.771355

**Authors:** Neda Mogharari, Marcin Marzejon, Klaudia Nowacka-Pieszak, Dawid Borycki

## Abstract

Monitoring muscle reperfusion after ischemia can help assess microvascular function. Late-arriving photons increase sensitivity to deeper tissue, but rapid field decorrelation requires fast sampling. We used interferometric near-infrared spectroscopy at 780, 852, and 1300 nm to measure forearm cuff responses in five participants. At 1300 nm, the late-gate relative blood flow index fell during occlusion and exceeded baseline after release. Post-release late-gate decorrelation times were 467 µs at 1300 nm and 229 µs at 852 nm. Slower decorrelation could ease sampling, although Monte Carlo simulations predicted 50-fold fewer late-gate photons per launched photon at 1300 nm than at 852 nm.

---

Measuring blood flow beneath the skin is challenging because light collected at the surface follows a range of paths, some confined to superficial tissue and others reaching deeper layers. Red blood cell motion along these paths causes the scattered optical field to fluctuate, and the decay of its autocorrelation provides a measure of flow. Diffuse correlation spectroscopy (DCS) is a well-established method for assessing microvascular blood flow from the temporal autocorrelation of scattered light intensity [1]. Conventional DCS uses continuous-wave illumination and integrates over photon times of flight and provides no intrinsic depth resolution. The resulting flow estimate therefore combines contributions from muscle and overlying tissue, making their responses difficult to distinguish.

Interferometric near-infrared spectroscopy (iNIRS) uses a frequency-swept laser to measure the field autocorrelation at selected photon times of flight (TOFs) [2,3]. Later-arriving photons have traveled farther through tissue and, on average, give greater weight to flow in deeper layers [4]. The difficulty is that the field decorrelates faster along these longer paths. Since iNIRS samples the field once per sweep, resolving the late-photon decay requires rapid sweeps, especially when blood flow increases.

A longer wavelength could relax the requirement for rapid sweeps. For a given path length and flow, the field decorrelates more slowly because the optical wavenumber is smaller and tissue scattering is weaker [5]. Previous work explored longer wavelengths for diffuse correlation spectroscopy at 1064 nm [6]. On the resting forehead, Mazumder et al. obtained a higher signal-to-noise ratio for late-photon correlations at 1060 nm than at 855 nm [7]. Measurements at 1064 nm also resolved changes in occipital blood flow during visual stimulation [8], and parallel receivers have enabled TOF-selective measurements at 852 and 1060 nm [9,10]. Time-domain DCS has also been demonstrated *in vivo* at 1000 nm, above the water absorption peak [11].

Extending iNIRS to the telecom band near 1300 nm should further slow speckle decorrelation. Stronger water absorption, however, preferentially attenuates light traveling along the long paths which decreases the late photons depth sensitivity (Fig. 1).

**Fig. 1.**
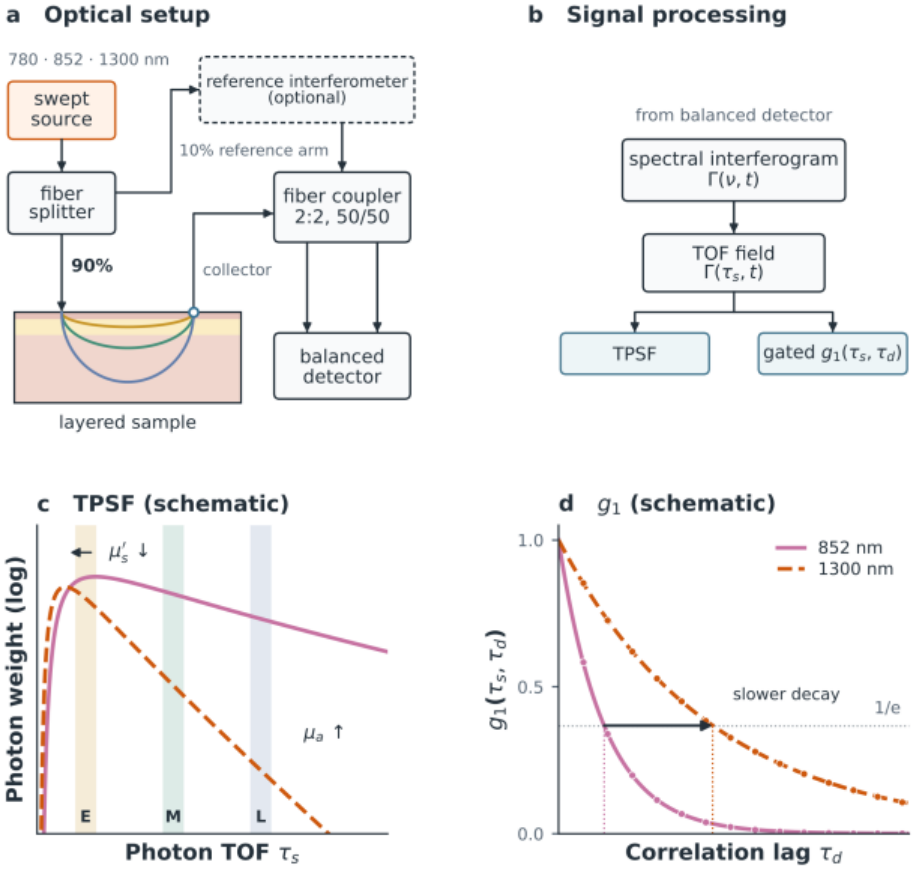
Principle of our optical setup and analysis. (a) A swept-source interferometer measures light scattered by tissue using balanced detection. (b) Each spectral interferogram yields the optical field as a function of photon time of flight (TOF). Its mean squared magnitude gives the temporal point-spread function (TPSF), and correlations across sweeps give the normalized field autocorrelation *g*_1_ within each TOF gate. (c) Stronger absorption at 1300 nm reduces the number of photons reaching the collector at late TOFs. Shading marks the early (E), middle (M), and late (L) gates. (d) At a given TOF, the slower decay of *g*_1_ at 1300 nm allows a longer interval between sweeps. Curves in (c) and (d) are schematic.

In this Letter, we quantify the trade-off between slower decorrelation and fewer late photons. We measured TOF-resolved field decorrelation in the forearm at 780, 852, and 1300 nm at rest, during cuff occlusion, and after release. A layered Monte Carlo model then estimated the fraction of launched photons reaching the collector in each TOF gate.

For Brownian motion in a homogeneous medium, the field autocorrelation decay rate scales as *ξ*∝ *k*^2^*αD*_*B*_*μ*′_*s*_*cτ*_*s*_/*n* (Eq. S1), where *k* is the optical wavenumber in tissue, *αD*_*B*_ is the blood-flow index (BFI) [12], 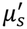 is the reduced scattering coefficient, *c*/*n* is the speed of light in tissue, and *τ*_*s*_ is the photon time of flight. At a given *τ*_*s*_ and BFI, the smaller wavenumber and weaker scattering at 1300 nm predict slower decorrelation. At a given wavelength, later gates select longer paths over which the field decorrelates faster.

Swept iNIRS measures *ξ* by correlating the field from successive laser sweeps within each TOF gate (Fig. 1). The resulting field autocorrelation *g*_1_(*τ*_*s*_, *τ*_*d*_) is sampled at correlation lags *τ*_*d*_ separated by one sweep period. A slower decay therefore allows a longer interval between sweeps. Whether that decay can be measured in a late gate also depends on how much light reaches the collector within that gate.

We used MCX [13] to simulate photon transport in a layered forearm at 780, 852, 1064, and 1300 nm. We included 1064 nm for comparison with earlier work [6–8]. The model comprised skin, adipose tissue, muscle, and bone, with a 10-mm source–collector separation (Table S1 [14–17]). We convolved each simulated TPSF with the measured instrument response function (IRF) at the corresponding wavelength. The IRF measured at 1300 nm was also used for 1064 nm. We then placed three 75-ps gates relative to the peak of each convolved TPSF. The BFI of each layer is an input to the simulation (Table S1). We multiplied the BFI of all layers by one common factor, chosen so that the simulated late-gate baseline decorrelation time at 852 nm matched the measured one, and used the same inputs at all wavelengths. The photon yields do not depend on this choice.

The photon loss at 1300 nm increased sharply with time of flight [Fig. 2(a)]. For equal numbers of launched photons, the collector received about one photon at 1300 nm for every six at 852 nm in the middle gate, and only one for every 50 in the late gate. Yet the late-gate field correlation after cuff release decayed most slowly at 1300 nm [Fig. 2(c)]. The 1064-nm decay fell between those at 852 and 1300 nm. Thus, even during the fastest phase of the simulated flow response, the longer wavelength allowed more time (*τ*_*d*_) between samples of the scattered field.

**Fig. 2.**
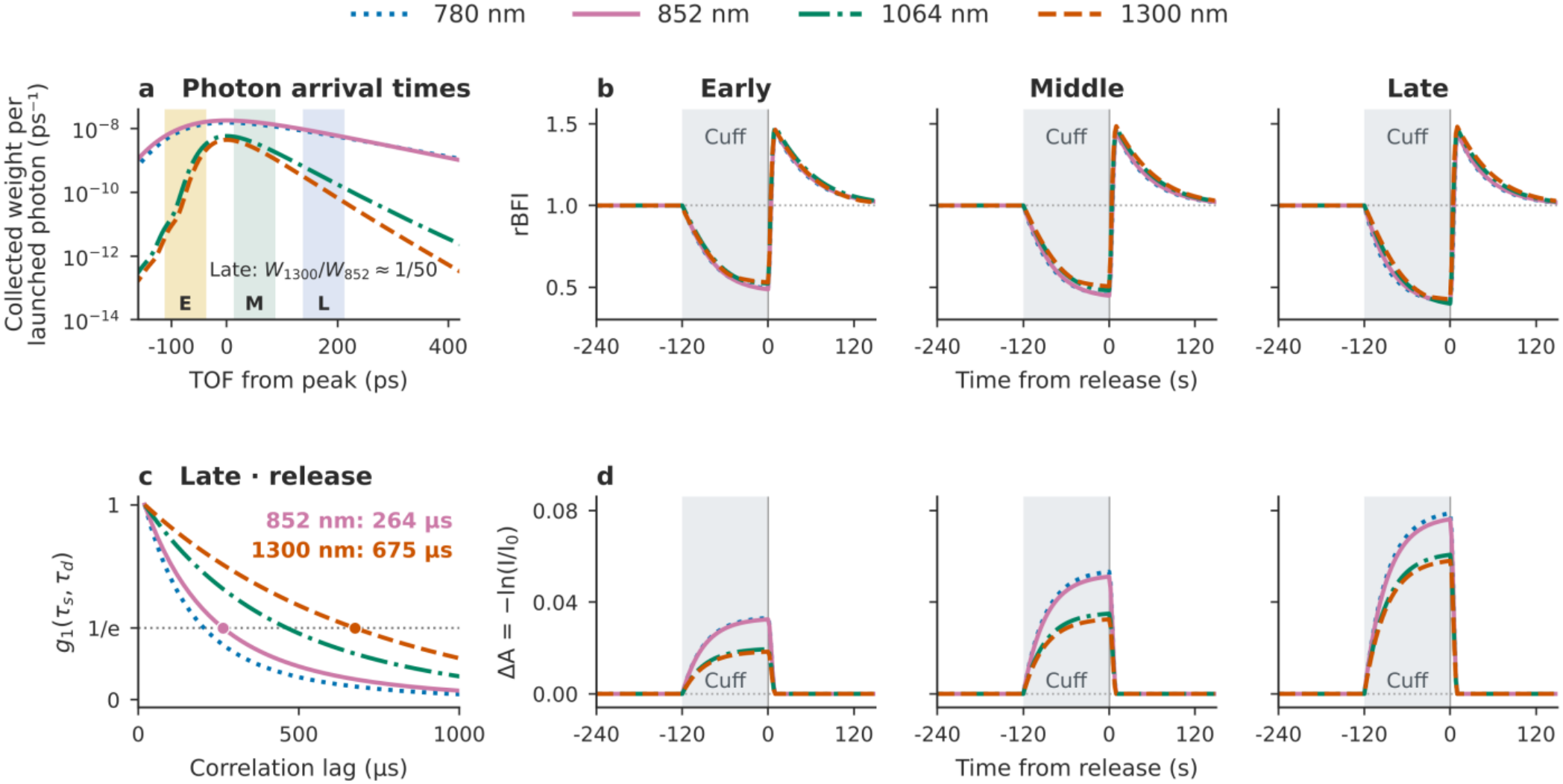
Simulated forearm response to cuff occlusion at four wavelengths. (a) Temporal point-spread functions (TPSF) plotted as collected photon weight per launched photon per picosecond. Time is relative to the TPSF peak at each wavelength. Colored bands mark the Early (E), Middle (M), and Late (L) gates. The total weight collected in the Late gate at 1300 nm was approximately 1/50 of that at 852 nm. (b) Relative blood-flow index (rBFI) in the three gates during cuff occlusion and after release. (c) Late-gate field autocorrelations after cuff release. The dotted horizontal line marks 1/e; dots mark the crossings at 852 and 1300 nm (Table S3). (d) Gate-resolved attenuation changes, Δ*A* = −ln[*I*(*t*)/*I*_0_], relative to baseline. Gray shading indicates cuff occlusion, with release at t=0. The simulations include 1064 nm for comparison with earlier work and show the expected responses without measurement noise.

To simulate cuff occlusion, we reduced the blood-flow index to 20% of baseline in muscle and 50% in superficial tissue and increased the absorption coefficient in both by 0.01 cm^−1^. At release, we restored baseline absorption and raised the blood-flow index to 150% of baseline in both regions. At all four wavelengths, the relative BFI (rBFI), calculated as the fitted field decay rate normalized to baseline (Eq. S2), fell further during occlusion in later gates [Fig. 2(b)]. The post-release peaks had similar amplitude across gates, and the larger cuff-to-peak change in the late gate arose mainly from the lower value reached during occlusion. The predicted attenuation change, Δ*A* = −ln[*I*(*t*)/*I*_0_], also increased from the early to the late gate [Fig. 2(d)]. At 1300 nm, the model therefore predicted a clear late-gate attenuation response even though relatively few photons reached the collector.

For the in vivo forearm measurements, we used two fiber Mach–Zehnder interferometers with balanced detection [Fig. 1(a)]. In the dual-wavelength instrument, a fiber wavelength-division multiplexer (RNN50HA, Thorlabs) coupled two distributed-feedback (DFB) lasers into a common measurement interferometer. The 780-nm source (EYP-DFB-0780-00020-1500-BFY12-0005) and the 852-nm source (EYP-DFB-0852-00015-1500-BFY12-0005), both from Eagleyard-Toptica, delivered 11 and 9 mW at the skin, respectively. The telecom instrument used a fiber-pigtailed DFB laser (PL-HDFB-1300-A-A81-PA-14BF, LD-PD Inc.) swept near 1300 nm and delivered 60 mW at the skin. In both instruments, successive sweeps were 20 µs apart. We measured the same five healthy participants (two women and three men, aged 28–44 years) with both instruments, in separate sessions. Forearm recordings were acquired at a source–detector separation of 10 mm during a 150-s baseline, a 120-s cuff occlusion at 180 mmHg, and a 150-s recovery after cuff release. The Commission of Bioethics at the Military Institute of Medicine, Poland, approved the study (90/WIM/2018). The study followed the Declaration of Helsinki, and all participants gave written informed consent.

The TPSFs and field autocorrelations were obtained with the iNIRS processing described previously [2]. In the model, the baseline TPSFs peaked at different photon times of flight across wavelengths [Fig. S1(a)]. To facilitate comparison, we aligned the TPSFs using the same procedure as in the simulations. For each recording, we set the time origin to the peak of its baseline TPSF and used that origin throughout occlusion and recovery. We selected three 75-ps gates for

Fig. 3, centered at −75, +50, and +175 ps relative to the baseline peak at each wavelength. This alignment places the gates at common temporal offsets, although their depth sensitivity can still vary with wavelength. In the Late gate (+175 ps), the mean TPSF intensity was 3.3% of the peak at 1300 nm, compared with 44.7% at 780 nm and 42.2% at 852 nm [Fig. 3(a)].

**Fig. 3.**
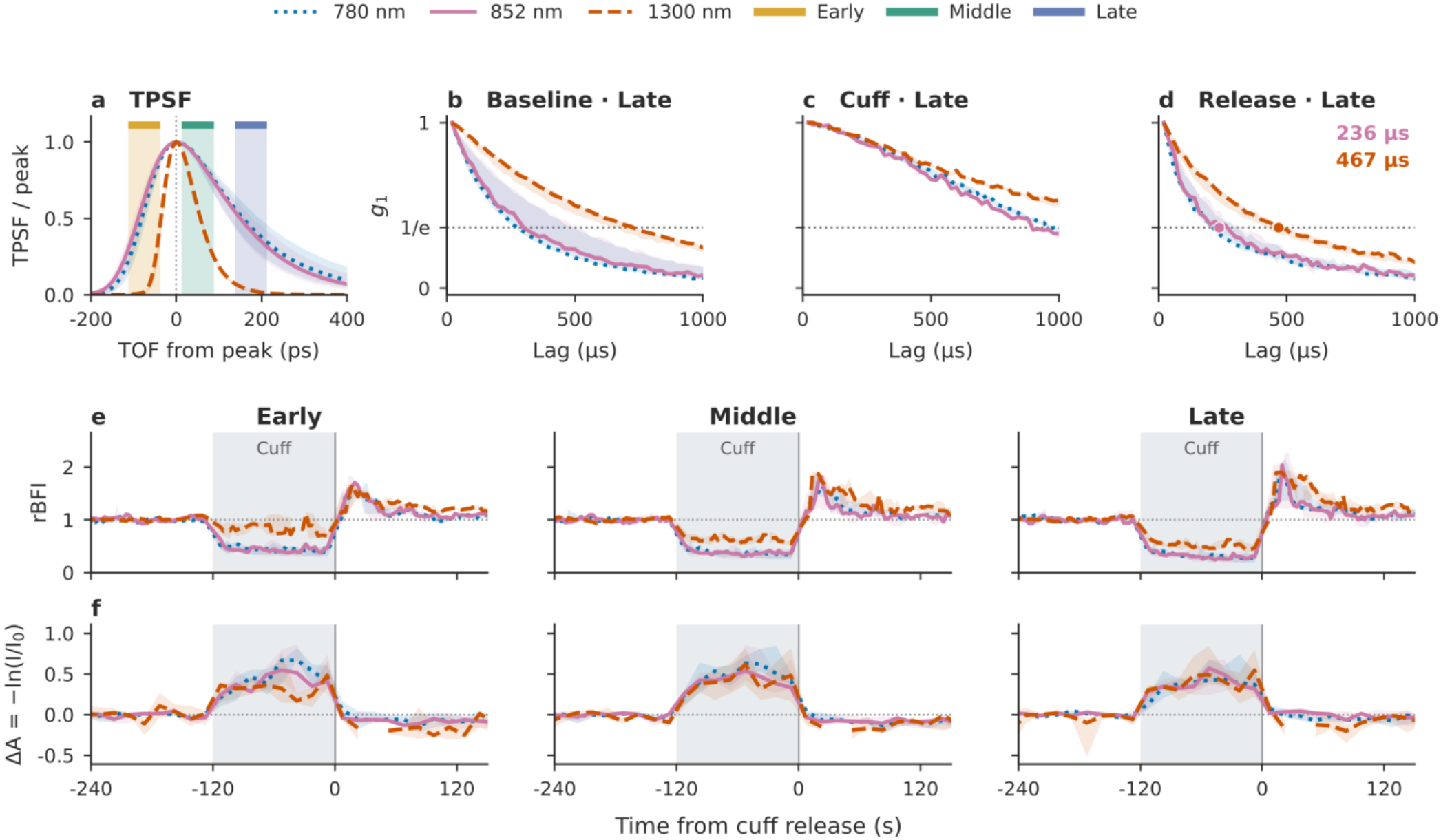
Forearm recordings during cuff occlusion (the same five participants with both instruments). (a) Baseline TPSFs normalized to their peaks; shaded bands mark the Early, Middle, and Late gates. (b–d) Late-gate field autocorrelations at baseline, in the final 30 s of occlusion, and in the first 30 s after release. Dots in (d) mark the 1/e crossings of the group curves at 852 and 1300 nm; the decay times in the text are medians of individual crossings. (e) Relative blood-flow index (rBFI) in the three gates, in 15-s moving windows. (f) Attenuation change, Δ*A* = −ln[*I*(*t*)/*I*_0_], where I is the TPSF summed over the gate and I_0_ its baseline median in each participant. Lines are group medians and bands are interquartile ranges (at least three participants); at 1300 nm the rBFI line also includes windows with two participants. Gray shading indicates cuff occlusion, with release at t=0.

Despite the low relative intensity in the Late gate at 1300 nm, median rBFI fell to 0.44 during the final 30 s of occlusion and rose to 1.59 during the first 30 s after release [Fig. 3(e)]. The corresponding values at 852 nm were 0.30 and 1.32. At 1300 nm, the decrease during occlusion was smaller in the Early gate, where median rBFI fell to 0.69. After accounting for broadening by the IRF, the model attributed only 0.3% of the photon pathlength in the Early gate to muscle (Table S2), consistent with the weaker response in that gate. Late-gate decorrelation times were longer at 1300 nm than at 852 nm, both at baseline (725 vs. 298 µs) and after release (467 vs. 229 µs). Figure S2 shows the individual Late-gate measurements, and Table S4 reports the sensitivity of the Late-gate results to gate width.

The simulations showed that the larger cuff-to-peak change in rBFI in later gates arose mainly from a deeper decline during occlusion. The post-release peak was similar across gates, as expected from the flow changes assigned to the tissue layers in the model. During occlusion, flow fell further in muscle than in superficial tissue, whereas after release both layers reached the same fraction of their respective baseline flow. The 1300-nm measurements showed the same ordering during occlusion, with median rBFI falling to 0.69 in the early gate and 0.44 in the late gate.

During cuff occlusion, attenuation increased in all three gates at each measured wavelength, as the model predicted [Figs. 2(d) and 3(f)]. The measured increase was, however, several times larger than in the model (0.63 versus 0.057 in the late gate at 1300 nm) and did not grow consistently from the early to the late gate [Fig. 3(f)]. The model therefore does not account for its size, and we do not interpret it quantitatively (Supplement 1). At 1300 nm we delivered 60 mW to the skin, compared with 11 and 9 mW at 780 and 852 nm; the higher skin exposure limit at 1300 nm permits this power [18], which partly offsets the lower photon yield. The record-to-record scatter of baseline late-gate rBFI was not larger at 1300 nm (median coefficient of variation, 11%) than at 852 nm (15%; Supplement 1).

These findings make 1300 nm a promising wavelength for flow-sensitive iNIRS. Even after cuff release, when decorrelation was fastest, the late-gate decay time was 467 µs at 1300 nm compared with 229 µs at 852 nm. At 1300 nm, the interval between field samples could therefore be approximately twice as long for the same number of samples per decay time. The main constraint is photon collection. At a 10-mm source–collector separation and for equal numbers of launched photons, the model predicted that the collected photon weight at 1300 nm was about one-sixth of that at 852 nm in the middle gate and one-fiftieth in the late gate. The availability of mature telecom-band sources and fiber components makes this wavelength attractive for further instrument development. A natural next step is to test camera-based parallel detection at 1300 nm [19]. Recording multiple speckles simultaneously could improve the precision of the late-gate correlation estimate, while the slower field decay relaxes the frame-rate requirement.

## Data availability

Data underlying the results presented in this paper are not publicly available at this time but may be obtained from the authors upon reasonable request.

## Supplemental document

See Supplement 1 for supporting content.

