## Supplementary material for "Telecom-band interferometric near-infrared spectroscopy (telecom iNIRS) trades late photons for slower tissue decorrelation"

This supplement describes the Monte Carlo model and its inputs (Table S1, Eqs. S1 and S2), the gates and the photon collection predicted in each of them (Table S2, Fig. S1), the comparison of the calibrated model with the forearm recordings (Table S3) and the processing of the recordings: the individual Late-gate measurements (Fig. S2), the robustness of the Late-gate results to gate width (Table S4) and the attenuation change of Fig. 3(f). Reference numbers refer to the list at the end of this document.

#### Monte Carlo model

We simulated photon transport with MCX [1] in a four-layer forearm (Table S1) at 780, 852, 1064 and 1300 nm, with an independent run of $10^{11}$ launched photons per wavelength. The tissue volume was 120 × 120 × 50 mm on a 0.5-mm isotropic grid, with a one-voxel air layer and refractive-index mismatch at the surface. A pencil beam entered at normal incidence, and a 1-mm-diameter collector with a numerical aperture of 0.39 lay 10 mm away. For every detected photon we stored its weight and, for each layer, its partial pathlength and momentum transfer. Times of flight (TOFs) were histogrammed in 1.25-ps bins. The collector is a geometric acceptance: coupling into single-mode fiber, detector quantum efficiency and reference-arm gain are not modeled, so collected weights can be compared between wavelengths and gates but are not absolute signal levels.

**Table S1.** Four-layer forearm model: thickness, baseline Brownian coefficient and optical coefficients at the four simulated wavelengths. Optical entries are $\mu_a$ / $\mu_s'$ in $cm^{-1}$.

| Layer | Thickness (mm) | $\alpha D_B$ ($cm^2\ s^{-1}$) | 780 nm | 852 nm | 1064 nm | 1300 nm |
| --- | --- | --- | --- | --- | --- | --- |
| Skin | 1.5 | $1.8 \times 10^{-9}$ | 0.142 / 19.7 | 0.122 / 17.5 | 0.2 / 16.8 | 0.500 / 15.6 |
| Adipose tissue | 3.5 | $9.2 \times 10^{-10}$ | 0.0862 / 11.5 | 0.0864 / 11.1 | 1.1 / 6.88 | 1.142 / 6.43 |
| Muscle | 15.0 | $9.2 \times 10^{-9}$ | 0.29 / 7.17 | 0.345 / 6.59 | 0.618 / 4.35 | 0.860 / 3.69 |
| Bone (terminal) | 30 (remainder) | $3.7 \times 10^{-11}$ | 0.13 / 9.15 | 0.13 / 8.38 | 0.345 / 7.02 | 0.600 / 5.40 |
| Source | — | see text | [2] | [2] | [3–5] | [3–5] |

All layers use an anisotropy of $g = 0.90$ and a refractive index of $n = 1.40$; the MCX scattering coefficient is $\mu_s = \mu_s'/(1 - g)$. Skin, adipose tissue and muscle at 780 and 852 nm follow Sayli et al. [2]. At 1064 and 1300 nm the skin absorption is a rounded prior based on Bashkatov et al. [3] (range considered at 1300 nm: 0.40–0.60 $cm^{-1}$) and the skin reduced scattering follows their spectral fit (Eq. 5 of Ref. [3]); adipose tissue and muscle use the human values of Haugen et al. [4,5]. Bone only closes the geometry: its 1300-nm value is a proxy and its 1064-nm value is interpolated. In the cuff simulation skin and adipose tissue form the superficial compartment and muscle the deep one. The Brownian coefficients are wavelength-independent. Their ratios between layers are assumed, and their common scale was set by one measured decay time (see below). The optical inputs come from different sources and populations and do not form a single measured tissue spectrum.

#### Instrument response and gates

Each simulated temporal point-spread function (TPSF) was convolved with a measured instrument response function (IRF). No IRF was measured at 1064 nm, so this model-only wavelength uses the 1300-nm profile. The three gates are 75 ps wide and span −112.5 to −37.5 ps (Early), +12.5 to +87.5 ps (Middle) and +137.5 to +212.5 ps (Late) from the peak of each convolved baseline TPSF. The same absolute windows were kept during occlusion and after release (Table S2, Fig. S1). No deconvolution is used.

#### Field dynamics and cuff protocol

Field autocorrelations were computed from the momentum transfers, assuming Brownian motion of scatterers in each layer. The initial decay rate of the dynamic part of the normalized field autocorrelation in a gate is

$$\xi_0 = 2\,\Sigma k_j^{2}\,\alpha D_{B\,j}\,\langle Q_j\rangle,\quad k_j = \frac{2\pi n_j}{\lambda}. \tag{S1}$$

$Q_j$ is accumulated dimensionless momentum transfer in layer $j$; brackets average detected, gate-weighted paths. $n_j$ is the refractive index, and the length of units of $\lambda$ (cm) must be consistent with $\alpha D_B$ $(cm^2/s)$. For a single homogeneous layer, the mean momentum transfer is approximately $\frac{\mu_s' c \tau_s}{n}$.

The simulated protocol follows the experiment: 150 s of baseline, 120 s of occlusion and 150 s of recovery, sampled every 2 s. During occlusion the Brownian coefficient falls to 0.2 of its baseline in muscle and to 0.5 in skin and adipose tissue, and absorption rises by 0.01 $cm^{-1}$ in the same three layers; bone is unchanged. After release, absorption returns to baseline and the Brownian coefficient is 1.5 times baseline in muscle, skin and adipose tissue. The transitions are prescribed: an exponential approach with a 30-s time constant in response to occlusion, a 10-s cosine rise at release and an exponential recovery with a 45-s time constant. These values are assumptions, and none was adjusted to the recordings.

Model and measurement use the same lag grid (20-µs steps from 20 µs to 1980 µs at 780 and 852 nm and to 2000 µs at 1300 nm; the 1064-nm model uses the 1300-nm grid) and the same relative blood-flow index (rBFI) estimator. For the rBFI, an offset exponential is fitted over 20–700 µs:

$$g_1(\tau_s, \tau_d) = A\,exp[-\xi(\tau_d - 20\ \mu s)] + C,\quad 20\ \mu s \leq \tau_d \leq 700\ \mu s \tag{S2}$$

$rBFI = \frac{\xi}{\xi_{baseline}}$ is a mixed-path fitted decay-rate ratio, not the compartment-average $\alpha D_B$; for a multi-exponential decay the fitted ratio need not equal the factor imposed on the layers. Fits with $R^2 \geq 0.80$ are accepted (bounds: A 0–1.5, C 0–1, $\xi$ $10^{-4}$–0.5 $µs^{-1}$; no model fit reached a bound). The simulated curves are noiseless.

The decay time $\tau_c$ is the lag at which $g_1$ first falls to 1/e. Modeled and measured curves are processed identically.

#### What was fitted and what was predicted

The Brownian coefficients $\alpha D_B$ of the layers are inputs to the simulation (Table S1). Their ratios between layers were assumed, and their common scale was chosen so that the modeled Late-gate baseline decay time at 852 nm equals the measured 298 µs, which gives $\alpha D_B = 9.2 \times 10^{-9}$ $cm^2\ s^{-1}$ in muscle. No other input was adjusted to the recordings. The photon collection in each gate (Table S2) depends on transport and the IRF only and does not depend on this scale. The decay times in the other gates, stages and wavelengths, the rBFI time courses and the attenuation changes are predictions of the calibrated model (Table S3). Uncertainties of the model are Monte Carlo sampling errors only; they do not include the uncertainty of layer thicknesses, optical coefficients or the assumed ratios of the Brownian coefficients.

### Gates and photon collection

**Table S2.** Gates and modeled photon collection. Windows are times of flight after launch for the three 75-ps width gates, placed relative to the peak of each IRF-convolved baseline TPSF (200.7, 195.7, 125.7 and 116.3 ps at 780, 852, 1064 and 1300 nm). The last three columns give the collected weight relative to 1300 nm in the same gate: for equal numbers of launched photons, for equal optical power and for power at the skin exposure limit.

| λ (nm) | Gate | Window after launch (ps) | Muscle fraction of path | Collected weight per launched photon | Equal photons | Equal power | Exposure-limited |
| --- | --- | --- | --- | --- | --- | --- | --- |
| 780 | Early | 88.2–163.2 | 0.022 | $6.94 \times 10^{-7}$ | 22.4 | 13.5 | 3.89 |
| 780 | Middle | 213.2–288.2 | 0.074 | $1.01 \times 10^{-6}$ | 5.41 | 3.25 | 0.939 |
| 780 | Late | 338.2–413.2 | 0.140 | $4.96 \times 10^{-7}$ | 46.4 | 27.9 | 8.05 |
| 852 | Early | 83.2–158.2 | 0.023 | $8.34 \times 10^{-7}$ | 26.9 | 17.7 | 7.12 |
| 852 | Middle | 208.2–283.2 | 0.069 | $1.16 \times 10^{-6}$ | 6.25 | 4.10 | 1.65 |
| 852 | Late | 333.2–408.2 | 0.131 | $5.38 \times 10^{-7}$ | 50.3 | 33.0 | 13.3 |
| 1064 | Early | 13.2–88.2 | 0.004 | $5.53 \times 10^{-8}$ | 1.79 | 1.46 | 1.46 |
| 1064 | Middle | 138.2–213.2 | 0.056 | $2.69 \times 10^{-7}$ | 1.44 | 1.18 | 1.18 |
| 1064 | Late | 263.2–338.2 | 0.190 | $2.44 \times 10^{-8}$ | 2.29 | 1.87 | 1.87 |
| 1300 | Early | 3.8–78.8 | 0.003 | $3.10 \times 10^{-8}$ | 1 | 1 | 1 |
| 1300 | Middle | 128.8–203.8 | 0.055 | $1.86 \times 10^{-7}$ | 1 | 1 | 1 |
| 1300 | Late | 253.8–328.8 | 0.183 | $1.07 \times 10^{-8}$ | 1 | 1 | 1 |

The muscle fraction is the mean share of the detected photon pathlength that lies in muscle. The Monte Carlo effective sample size is at least $3.2 \times 10^4$ in every gate (relative standard error of the collected weight at most 0.6%). The 1064-nm rows are model-only.

For equal detection efficiency the detected photon rate is proportional to optical power × wavelength × collected weight per launched photon, so the equal-power ratio is the equal-photon ratio multiplied by $\lambda/(1300\ \mathrm{nm})$. The exposure-limited column further divides by the ratio of the maximum permissible skin exposures. For exposures longer than 10 s this limit is $2000\ C_4\ \mathrm{W\ m^{-2}}$ between 400 and 1400 nm [6], with $\log_{10}C_4 = 0.002(\lambda/\mathrm{nm} - 700)$ up to 1050 nm and $C_4 = 5$ from 1050 to 1400 nm, which permits 3.46 and 2.48 times more power at 1300 nm than at 780 and 852 nm, and the same power as at 1064 nm. In the Late gate the collector receives 50 times less weight at 1300 nm than at 852 nm for equal launched photons, 33 times less at equal power and 13 times less at exposure-limited power; in the Middle gate the three ratios are 6.3, 4.1 and 1.7.

The Early gate lies on the rising edge of the TPSF. At 1300 nm it spans 3.8–78.8 ps after launch and therefore straddles the direct transit time of 47 ps over 10 mm ($n = 1.40$). Its content is set by the IRF as much as by tissue transport, and only 0.3% of its photon pathlength lies in muscle.

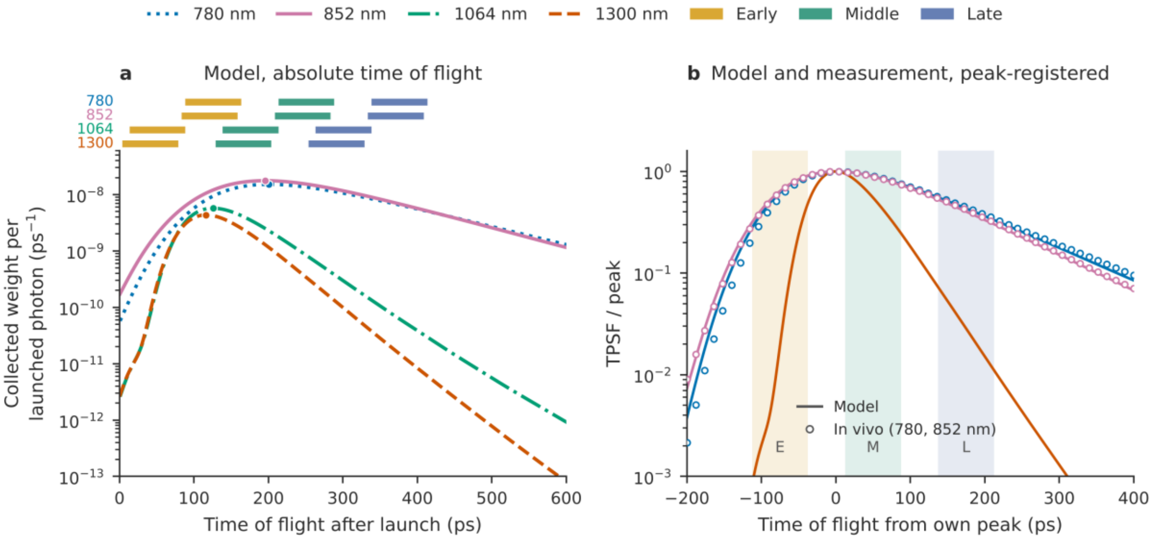


**Fig. S1.** TPSFs and gates. (a) Simulated baseline TPSFs after convolution with the IRF, on the absolute TOF axis. Dots mark the peaks. Horizontal bars mark the Early, Middle and Late gates of each wavelength, which share peak-relative offsets but cover different absolute times of flight. (b) Model TPSFs (lines) and the measured group-median TPSFs at 780 and 852 nm (circles), normalized and registered to their peaks, with the common peak-relative gates shaded. The recordings are registered to their baseline peaks and are not placed on an absolute TOF axis.

Gate-averaged, peak-normalized TPSF values in the Early/Middle/Late gates were 0.610/0.886/0.436 in the model and 0.558/0.893/0.447 in vivo at 780 nm, and 0.631/0.881/0.407 and 0.622/0.884/0.422 at 852 nm [Fig. S1(b)]. At 1300 nm the measured values were 0.091/0.582/0.033. These normalized values describe TPSF shape; absolute collection is given in Table S2.

#### Model and measurement in the same gates

**Table S3.** Decay time $\tau_c$ and rBFI in the three gates: calibrated model / in vivo group median. In vivo decay times are medians of five participants, with the interquartile range in parentheses, at baseline, in the last 30 s of occlusion and in the first 30 s after release. rBFI is given for the last 30 s of occlusion, the first 30 s after release and the post-release peak: the largest group median in four non-overlapping 15-s bins within 60 s, with model and measurement processed identically (the model is sampled at the times of the accepted measured fits). The 1064-nm rows are model-only and use the model time grid.

| λ (nm) | Gate | $\tau_c$ baseline (µs) | $\tau_c$ occlusion (µs) | $\tau_c$ release (µs) | rBFI occlusion | rBFI release | rBFI peak |
| --- | --- | --- | --- | --- | --- | --- | --- |
| 780 | Early | 531 / 592 (557–838) | 805 / 1148 (1144–1158) | 456 / 586 (390–651) | 0.50 / 0.40 | 1.36 / 1.44 | 1.36 / 1.47 |
| 780 | Middle | 346 / 419 (400–651) | 644 / 1090 (1054–1091) | 301 / 383 (263–476) | 0.46 / 0.35 | 1.35 / 1.37 | 1.34 / 1.65 |
| 780 | Late | 226 / 273 (267–487) | 496 / 957 (956–977) | 205 / 213 (200–297) | 0.42 / 0.28 | 1.33 / 1.40 | 1.33 / 1.81 |
| 852 | Early | 643 / 630 (604–855) | 894 / 1094 (1094–1148) | 557 / 491 (377–678) | 0.50 / 0.46 | 1.37 / 1.45 | 1.37 / 1.65 |
| 852 | Middle | 450 / 459 (447–658) | 761 / 1088 (1046–1093) | 388 / 342 (324–478) | 0.46 / 0.37 | 1.35 / 1.36 | 1.35 / 1.81 |
| 852 | Late | 298 / 298 (287–498) | 615 / 896 (893–900) | 264 / 229 (199–273) | 0.42 / 0.30 | 1.34 / 1.32 | 1.34 / 1.81 |
| 1064 | Early | 994 / — | 1101 / — | 929 / — | 0.53 / — | 1.39 / — | 1.39 / — |
| 1064 | Middle | 794 / — | 1003 / — | 702 / — | 0.49 / — | 1.38 / — | 1.38 / — |
| 1064 | Late | 541 / — | 886 / — | 464 / — | 0.41 / — | 1.37 / — | 1.37 / — |
| 1300 | Early | 1089 / 1073 (1024–1171) | 1150 / 1363 (1336–1363) | 1047 / 860 (764–914) | 0.54 / 0.69 | 1.38 / 1.57 | 1.39 / 1.44 |
| 1300 | Middle | 968 / 875 (796–940) | 1095 / 1305 (1282–1337) | 895 / 633 (573–657) | 0.51 / 0.60 | 1.40 / 1.43 | 1.41 / 1.74 |
| 1300 | Late | 771 / 725 (660–744) | 1022 / 1291 (1242–1309) | 675 / 467 (420–499) | 0.43 / 0.44 | 1.39 / 1.59 | 1.40 / 1.81 |

The 852-nm Late-gate baseline decay time (298 µs) set the common scale of the Brownian coefficients, so the model reproduces it by construction. In the other gates and wavelengths the ratio of the modeled to the measured decay time is 0.82–1.11 at baseline; it is 0.52–0.84 during occlusion and, after release, 0.78–1.16 at 780 and 852 nm and 1.22–1.45 at 1300 nm. The model predicts that the Late-gate baseline decay is 2.59 times slower at 1300 nm than at 852 nm; the measured ratio of medians is 2.43. During occlusion the model suppresses rBFI less than measured at 780 and 852 nm and, in the Early and Middle gates, more than measured at 1300 nm; the two agree in the 1300-nm Late gate

(0.43 and 0.44). After release the model peaks at 1.33–1.41 in every gate, as expected when all perfused layers rise by the same factor, whereas the measured peaks range from 1.44 to 1.81 and are lowest in the Early gate at each wavelength. The prescribed physiology thus reproduces the direction of the response but not its size, and we did not tune it. The ordering of the measured peaks is a group-level observation in gates that were chosen on these recordings; it was not tested in individual participants.

### Processing of the forearm recordings

#### Participants, gates and record selection

Five healthy volunteers with no known pathology took part: two women and three men, aged 28 to 44 years (median, 40 years). Three had Fitzpatrick skin type I and two had type III. The same five participants were measured with both instruments, in separate sessions.

Each baseline TPSF was registered to its peak after correction for IRF drift, and the three gates of Table S2 were applied at fixed offsets from that peak throughout the recording. The gate width (75 ps) and centers (−75, +50 and +175 ps) were chosen after exploratory comparisons on these same recordings. Table S4 therefore reports the sensitivity to that choice; it is not an independent validation. Time courses are aligned to the recorded release marker.

Each record was fitted in each gate as in Eq. (S2), and fits with $R^2 \geq 0.80$ were accepted: 99.7–100% of the fits per gate at 780 nm (775 records), 95.7–99.2% at 852 nm (773 records) and 93.9–100% at 1300 nm (604 records). Each accepted rate was divided by the baseline rate of the same participant and gate (30–120 s after the start of the recording). Stage values are medians over participants of each participant’s median over the accepted records in the window (at least three records). The 15-s bins and the group medians shown as lines with bands require at least three participants. Missing records were not imputed. Figure 3(e) displays a 15-s median window moved in 3-s steps within each phase, so that no window spans cuff inflation or release, followed by the median across participants; Fig. 3(f) uses non-overlapping 15-s bins.

Decay times were determined from each participant’s stage autocorrelation (baseline, last 30 s of occlusion, first 30 s after release) as the first descending 1/e crossing.

#### Individual Late-gate measurements

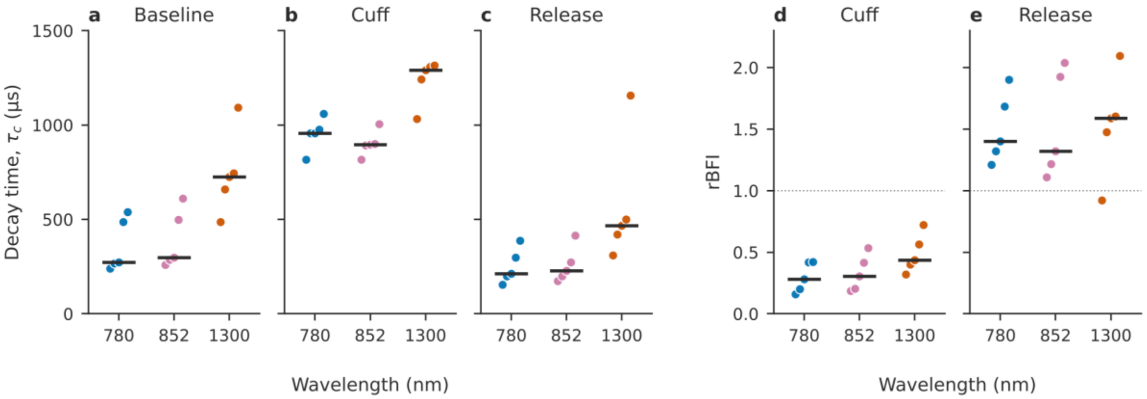


**Fig. S2.** Individual measurements in the Late gate (+137.5 to +212.5 ps from the baseline TPSF peak). Each point is one participant; bars mark group medians. (a–c) Decay time $\tau_c$ (lag at which $g_1$ first falls to 1/e) at baseline, in the last 30 s of occlusion and in the first 30 s after release. (d,e) rBFI in the last 30 s of occlusion and in the first 30 s after release (median of each participant’s accepted records; dotted line: baseline). Five participants contributed to every group. The same five participants were measured at all three wavelengths: the 780- and 852-nm points come from the same recordings, and the 1300-nm points from separate sessions. Points are offset horizontally for legibility.

At 1300 nm all five participants had a longer Late-gate decay time during occlusion than at baseline (1032–1316 µs against 486–1092 µs) and an rBFI below baseline (0.32–0.72). In the first 30 s after release, four of the five exceeded baseline (rBFI 1.48–2.10; decay times 310–499 µs) and one did not (rBFI 0.92; decay time 1156 µs against 1092 µs at baseline). At 780 and 852 nm all five participants fell below baseline during occlusion (rBFI 0.16–0.53) and exceeded it after release (1.11–2.04). The 1300-nm group medians quoted in the main text thus describe all five participants during occlusion and four of five after release.

As a measure of precision we computed, for each participant, the coefficient of variation of the Late-gate rBFI over the accepted baseline records (240 to 120 s before release). Its median over participants (range) was 15% (10–41%) at 780 nm, 15% (10–41%) at 852 nm and 11% (9–14%) at 1300 nm. The record-to-record scatter at 1300 nm was thus no larger than at the shorter wavelengths, although the sessions and the optical powers differ.

#### Robustness of the Late-gate results

**Table S4.** Robustness of the Late-gate results to gate width: the primary 75-ps gate and a 100-ps gate at the same center. Decay times $\tau_c$ are medians of five participants. rBFI is the group value in the last 30 s of occlusion and in the first 30 s after release; it is referenced to baseline.

| Stage | λ (nm) | $\tau_c$, 75 ps (µs) | $\tau_c$, 100 ps (µs) | rBFI, 75 ps | rBFI, 100 ps |
| --- | --- | --- | --- | --- | --- |
| Baseline | 780 | 273 | 279 | — | — |
| Baseline | 852 | 298 | 307 | — | — |
| Baseline | 1300 | 725 | 731 | — | — |
| Occlusion | 780 | 957 | 958 | 0.28 | 0.28 |
| Occlusion | 852 | 896 | 905 | 0.30 | 0.31 |
| Occlusion | 1300 | 1291 | 1295 | 0.44 | 0.45 |
| Release | 780 | 213 | 215 | 1.40 | 1.40 |
| Release | 852 | 229 | 235 | 1.32 | 1.32 |
| Release | 1300 | 467 | 477 | 1.59 | 1.56 |
| Baseline | 1300 / 852 | 2.43 | 2.38 | — | — |
| Occlusion | 1300 / 852 | 1.44 | 1.43 | — | — |
| Release | 1300 / 852 | 2.04 | 2.03 | — | — |

The 1300 / 852 rows are ratios of group medians. Widening the Late gate to 100 ps changes the decay times by at most 3% and rBFI by about 0.02 or less; the 1300/852 ratio of decay times changes from 2.43 to 2.38 at baseline, from 1.44 to 1.43 during occlusion and from 2.04 to 2.03 after release. In the model, the wider gate lowers the 852/1300 ratio of collected weight from 50 to 46 for equal launched photons. The Middle gate is identical in the two width schemes. Narrowing the Early gate to 50 ps leaves its 1300-nm rBFI during occlusion at 0.69 and lowers its value in the first 30 s after release from 1.57 to 1.41.

#### Attenuation change in Fig. 3(f)

Figure 3(f) shows the attenuation change $\Delta A = -\ln[I(t)/I_0]$, where I is the TPSF summed over the gate and $I_0$ is baseline median in the same participant (30–120 s after the start of the recording). The TPSF is an output of the iNIRS processing described in Ref. [7]. In the last 30 s of occlusion the Late-gate group medians were 0.44, 0.33 and 0.63 at 780, 852 and 1300 nm, that is, 4 to 11 times the modeled values of 0.078, 0.075 and 0.057 [Fig. 2(d)], which follow from the assumed absorption increase of 0.01 $cm^{-1}$. The modeled change grows with photon pathlength from the Early to the Late gate (from 0.033 to 0.078 at 780 nm), whereas the measured change did not (Early, Middle and Late gates, 780 nm: 0.42, 0.51 and 0.44; 852 nm: 0.43, 0.44 and 0.33; 1300 nm: 0.33, 0.74 and 0.63). The model therefore does not account for the size of the measured $\Delta A$, and we do not convert it to an absorption change.
